# Sex differences in post-traumatic epilepsy after fluid percussion injury in rats

**DOI:** 10.64898/2026.12.01.770643

**Authors:** Runxuan Lin, Debbie Chong, Tamara Baker, Zining Liu, Mohit Javalgekar, Idrish Ali, Emma Braine, Nigel C. Jones, Yifan Huang, Sandy R. Shultz, Terence J. O’Brien, Pablo M. Casillas-Espinosa

## Abstract

Whether sex alters epilepsy risk after traumatic brain injury remains unknown in patients, because sex is confounded by injury mechanism, severity and age. We compared post-traumatic epilepsy between male and female rats with matched injury and investigated whether acute injury responses and sex hormones were relevant to epileptogenesis. Moderate to severe lateral fluid percussion injury was induced in 117 male and 130 female Sprague-Dawley rats. Apnoea, pain-reflex and self-righting durations were recorded after injury, and neuromotor function was scored over 21 days. Serum oestradiol and progesterone were measured in females 7 days after injury. Seven months after injury, continuous video-electroencephalography was recorded for 30 days. With comparable impact, females recovered reflexes and neuromotor function faster than males. Post-traumatic epilepsy developed in 41.4% of males and 23.0% of females (odds ratio 2.37, 95% confidence interval 1.12–5.02; p = 0.02). Among rats without epilepsy, females also recovered faster than males from Day 2 to Day 7 (p = 0.03). Females that developed epilepsy had lower Day-7 oestradiol than those that did not (29.3 versus 34.8 pg/mL; p = 0.04), whereas progesterone did not differ (p = 0.57). Oestradiol level correlated with apnoea (r = 0.33; p = 0.05) and inversely with pain-reflex duration (r = −0.36; p = 0.03). With matched injury, male rats were more susceptible to post-traumatic epilepsy than females, so biological sex is a determinant of post-traumatic epileptogenesis. In females, lower post-injury oestradiol was associated with later epilepsy, which makes oestrogen signalling a candidate mechanism.

## Introduction

Traumatic brain injury (TBI) is a leading cause of death and disability in children and young adults worldwide, with substantial social and economic costs ^1^. Although TBI affects both sexes, studies in females are limited, particularly for long-term outcomes such as post-traumatic epilepsy (PTE) ^2,3^. Growing recognition of TBI from events such as intimate partner violence makes sex-specific research in both clinical and preclinical settings increasingly important ^4,5^.

Sex differences in TBI outcomes are reported, but inconsistently. Clinically, females are less likely to need intensive care and have shorter hospital stays ^6^, but have more post-concussion symptoms and poorer psychiatric outcomes ^7,8^. In preclinical studies, male rodents show greater neuromotor and working-memory impairment after TBI ^9,10^. After mild TBI, males show more anxiety-like behaviour, whereas females exhibit more depressive-like behaviour ^11,12^. Juvenile rats show no sex difference in neuromotor function ^13^, and ovariectomised females perform like males and improve after progesterone treatment ^14^, pointing to a hormonal influence ^15^. Most of these studies used mild injury, leaving moderate to severe TBI largely unexplored.

PTE is defined as recurrent unprovoked seizures occurring at least one week after TBI ^16,17^. PTE develops in 15–20% of people after severe TBI ^16,18,19^. Whether its risk differs by sex is unresolved, because clinical cohorts are predominantly male ^20,21^. One cohort reported a higher PTE rate in females after mild TBI, which could also reflect a higher reporting frequency ^16^. Another study reported no sex difference in early post-traumatic seizures ^22^. Our analysis of the Victorian State Trauma Registry found a trend towards a higher risk of PTE in men two years after injury ^18^. In patients, sex is confounded by injury mechanism, severity and age at injury ^5,20,23^. Clinical data therefore cannot isolate the effect of biological sex.

To separate biological sex from confounders, animal models with matched injuries in both sexes should be used. A recent study in mice found a lower PTE incidence in females after controlled cortical impact, but groups were small and hormones were not measured ^24^. In this study, we compared acute injury responses, recovery and PTE between male and female rats after lateral fluid percussion injury (LFPI) under controlled conditions. By stratifying animals retrospectively by PTE outcome, we explored whether acute injury responses differed between PTE and sex groups. In females, we also investigated whether Day-7 serum oestradiol and progesterone differed by PTE outcome and were associated with the acute injury response. These exploratory analyses were designed to identify candidate biomarkers and mechanisms of post-traumatic epileptogenesis for future testing.

## Methods

### Animals

Ten-week-old male (n = 117) and female (n = 130) Sprague-Dawley rats were received from the Monash Animal Research Platform and acclimatised for one week. Sex refers to biological sex as designated by the supplier. All procedures performed in this study involving animals were approved by the Alfred Health Alliance Animal Ethics Committee (ethics number E/8166/2021/M) following the guidelines of the Australian code of practice for the use of animals for scientific purposes by the Australian National Health and Medical Research Council. All procedures were also conducted in accordance with the US Public Health Service Policy on Humane Care and Use of Laboratory Animals. Animals were individually housed under a 12 h light/12 h dark cycle. This study is reported in accordance with the ARRIVE 2.0 guidelines ^25^.

### Craniotomy and LFPI induction

The craniotomy and LFPI procedures were conducted as described previously ^26–28^. Under isoflurane anaesthesia (5% induction, 1.5%–2.5% maintenance with oxygen) and pain management (buprenorphine 0.05 mg/kg and carprofen 5 mg/kg subcutaneous injection; bupivacaine 1 mg/kg subcutaneous infiltration), animals underwent a 5 mm left parietal craniotomy to expose the dura using a motorised drill with coordinates of −4.5 mm in male rats and −4.0 mm in female rats posterior to Bregma (AP); 2.5 mm left of the midline (ML). The AP coordinates in female rats were adjusted to ensure the craniotomy remained at the centre of the left parietal bone, thus generating an impact over the same brain regions as in males. An injury hub was built using the female end of an 18G Luer lock needle adapter covering the edges of the craniotomy and fixed with Vertex self-curing dental cement (3D Systems, the Netherlands). TBI was induced with a fluid percussion device (AmScien Instruments, Model FP302, USA). At the first response of the hindlimb pain reflex,^29^ rats received a fluid percussion pulse to the brain with a pressure of 2.6–3.1 atmospheres. After the pulse, acute injury responses were assessed using time to first continuous and voluntary respiration (apnoea duration); time to first toe pinch reflex (pain-reflex duration); and time to first self-righting response (self-righting duration). After surgery, supportive care including water, mash food, pain management and subcutaneous hydration with Hartmann’s solution was provided to ensure the recovery of animals. Body weight was recorded daily from Day 1 to Day 7 after TBI and other surgeries, then weekly as required by the ethics approval. Weights were acquired in the morning before supportive care was given.

### Neuromotor function assessment (neuroscore)

The neuroscore assesses forelimb and hindlimb contraflexion, lateral pulsion and angle-board performance after LFPI, as described previously ^29,30^. Contraflexion and lateral pulsion are each scored 0–4 per limb or side and the angle board 0–4, giving a total from 0 (maximal impairment) to 28 (normal). For the angle board, the maximal angle at which the rat held its position for at least 5 seconds was recorded facing uphill, left and right; after injury, testing started 10° below the baseline angle and one point was deducted for each 2.5° reduction. Neuroscores were recorded by a blinded experimenter before TBI (baseline, Day 0) and on Days 2, 7, 14 and 21 post-TBI. Early recovery was calculated as the improvement in neuroscore from Day 2 to Day 7.

### Serum hormone measurements

Serum oestradiol and progesterone were quantified in female rats with Day-7 serum. Samples were randomly selected according to assay capacity and sample availability. Oestradiol was analysed in 45 animals (TBI+PTE, n = 12; TBI−PTE, n = 33). Progesterone was assayed in 40 animals (TBI+PTE, n = 12; TBI−PTE, n = 28); after exclusion of one TBI−PTE outlier (identified by the ROUT method, Q = 5%), 39 animals were included in the group comparison (TBI+PTE, n = 12; TBI−PTE, n = 27); the group difference was unchanged when this value was retained (Welch’s t-test, p = 0.85). Blood was collected from female rats by tail vein puncture on Day 7 after LFPI, using serum separator tubes (McFarlane, Australia). Samples were allowed to clot for 30 minutes at room temperature and centrifuged at 6000×g for 1 minute at 4°C. Oestradiol and progesterone concentrations were measured using Rat Estradiol Rapid ELISA (EELR015, Invitrogen, USA) and Rat Progesterone Rapid ELISA (EELR018, Invitrogen, USA), respectively, according to the manufacturer’s instructions. Samples were diluted five-fold for oestradiol and ten-fold for progesterone and assayed in duplicate.

### EEG electrode implantation

Electrode implantation was done 7 months after LFPI surgery, at the time when >30% of male rats are expected to develop PTE ^31^. The procedure was conducted as described previously ^26,30,32^. Briefly, under isoflurane-induced anaesthesia (5% induction, 1.5%–2.5% maintenance with oxygen), six epidural screw electrodes (E363/120/2.4, Plastics One, USA) were placed at the following coordinates: (P1 & P2, Fig 1) 2.5 mm left and right of the midline (ML ±2.5 mm), 1.72 mm posterior to Bregma (AP −1.72 mm); (O1 & O2) 2.5 mm left and right of the midline (ML ±2.5 mm), 7.56 mm posterior to Bregma (AP −7.56 mm); ground and reference screw electrodes (0–80 × 1/8, Plastics One, USA) were placed 1–2 mm posterior to Lambda point. After inserting all electrodes into a pedestal adaptor (E363, Plastics One, USA), the recording electrodes were secured in position with acrylic dental cement (Vertex, the Netherlands). Only animals without welfare concerns and with a complete and continuous electroencephalography (EEG) recording were included in the PTE analyses. Animals reaching pre-defined endpoints were euthanised with pentobarbitone (160 mg/kg) under 5% isoflurane anaesthesia and excluded.

**Figure 1.**
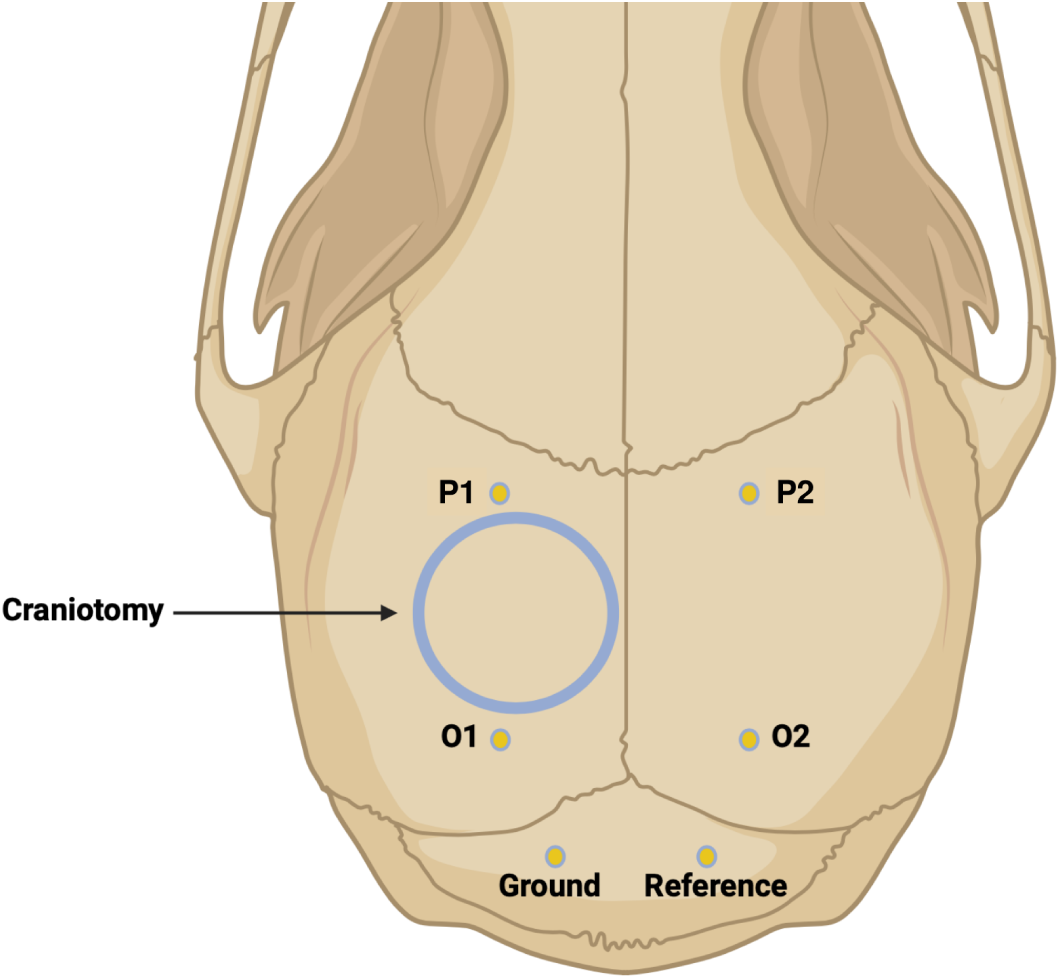
Position of craniotomy and electrodes. The craniotomy was drilled to the left of the sagittal suture. Six epidural electrodes were placed: P1 and P2 above the parietal cortex, O1 and O2 above the left and right occipital cortex, and ground and reference electrodes over the left and right occipital bone, respectively.

### Video-EEG acquisition and phenotyping of animals that develop PTE

Seven days after electrode implantation, animals were connected to the Neuvo EEG amplifier (Compumedics, Australia) using flexible shielded cables (E363/E363, 50 cm, Plastics One, USA). Video-EEG data were recorded continuously for 30 days with Profusion 6 software (Compumedics, Australia), unfiltered and digitised at 1 kHz. EEG recordings were analysed for seizures using the semi-automated software Assyst that we described before ^26^. The duration and severity of each seizure were also recorded. A seizure was defined as an episode of repetitive rhythmic epileptiform discharges >2 Hz with a characteristic pattern with quasi-rhythmic spatiotemporal evolution (i.e. gradual change in frequency, amplitude, morphology and location), that was three times the baseline amplitude and lasted at least 10 seconds ^27,32^. Seizure class was assigned using a modified Racine scale ^33^: (1) facial twitching; (2) head nodding; (3) unilateral forelimb clonus; (4) bilateral forelimb clonus and rearing; and (5) rearing and loss of balance ^32^.

### Statistical analysis

Normality (Shapiro–Wilk test) and equality of variances were tested before all statistical comparisons. If a data set displayed a skewed distribution or unequal variances, non-parametric tests were performed. Parametric data were reported as mean and standard deviation (SD); non-parametric data were reported as median and inter-quartile range (IQR). Apnoea duration, pain-reflex duration and self-righting duration were compared between sexes using Mann–Whitney U tests and among the four sex and outcome groups using Kruskal–Wallis tests followed by Dunn’s *post hoc* analysis. Body weight and neuroscore over time were analysed using two-way repeated measures ANOVA (sex or group × time) with the Geisser–Greenhouse correction, and F values with degrees of freedom are reported for each effect; Tukey’s *post hoc* analysis was used for the four-group comparisons. Impact pressure was compared using Welch’s t-test between sexes and one-way ANOVA among the four groups. Day-7 neuroscore was compared between sexes using the Mann–Whitney U test. Changes in neuroscore were compared using the Mann–Whitney U test between sexes and Kruskal–Wallis tests among the four groups. Recovery of neuroscore from Day 2 to Day 7 was further analysed using receiver operating characteristic (ROC) analysis to evaluate the discriminative ability of the neuroscore recovery. PTE incidence and post-impact mortality were compared between sexes using Pearson’s chi-square test; the odds ratio with 95% confidence interval (CI) was calculated from the 2×2 contingency table. Seizure-characteristic analyses were performed within epileptic rats only. Seizure duration was calculated as the mean seizure duration per epileptic rat and analysed using the Mann–Whitney U test. Total seizure number per epileptic rat and seizure class (between sexes) were compared using Mann–Whitney U tests. For the serum hormone analyses, normality was assessed using the Shapiro–Wilk test. Oestradiol and progesterone concentrations were compared using Welch’s unpaired t-test. Outliers were screened with the ROUT method in Prism; one progesterone value was excluded (see Serum hormone measurements) and no oestradiol value met the outlier criterion. Associations between each hormone and the acute injury measures were assessed using two-sided Spearman correlations (oestradiol, n = 36; progesterone, n = 37). All statistical analyses were done using GraphPad Prism 10.5 (GraphPad Software Inc., USA).

## Results

### Male and female rats exhibit distinct acute injury responses and recovery trajectories after TBI

A similar impact pressure was delivered in both male and female rats (p > 0.05; Fig 2A). Post-impact mortality did not differ significantly between sexes. Female rats (median = 75 s, IQR = 34–148 s), however, exhibited a significantly longer apnoea duration than males (median = 61 s, IQR = 34–78 s; p = 0.02). In contrast, male rats displayed prolonged pain-reflex (median = 590 s, IQR = 396–818 s) and self-righting durations (median = 2098 s, IQR = 1525–2833 s) relative to females (pain reflex: median = 443 s, IQR = 361–580 s, p < 0.01; self-righting: median = 1386 s, IQR = 885–2547 s, p < 0.01; Fig 2B to D), suggesting slower acute recovery of consciousness and motor responses in males.

**Figure 2.**
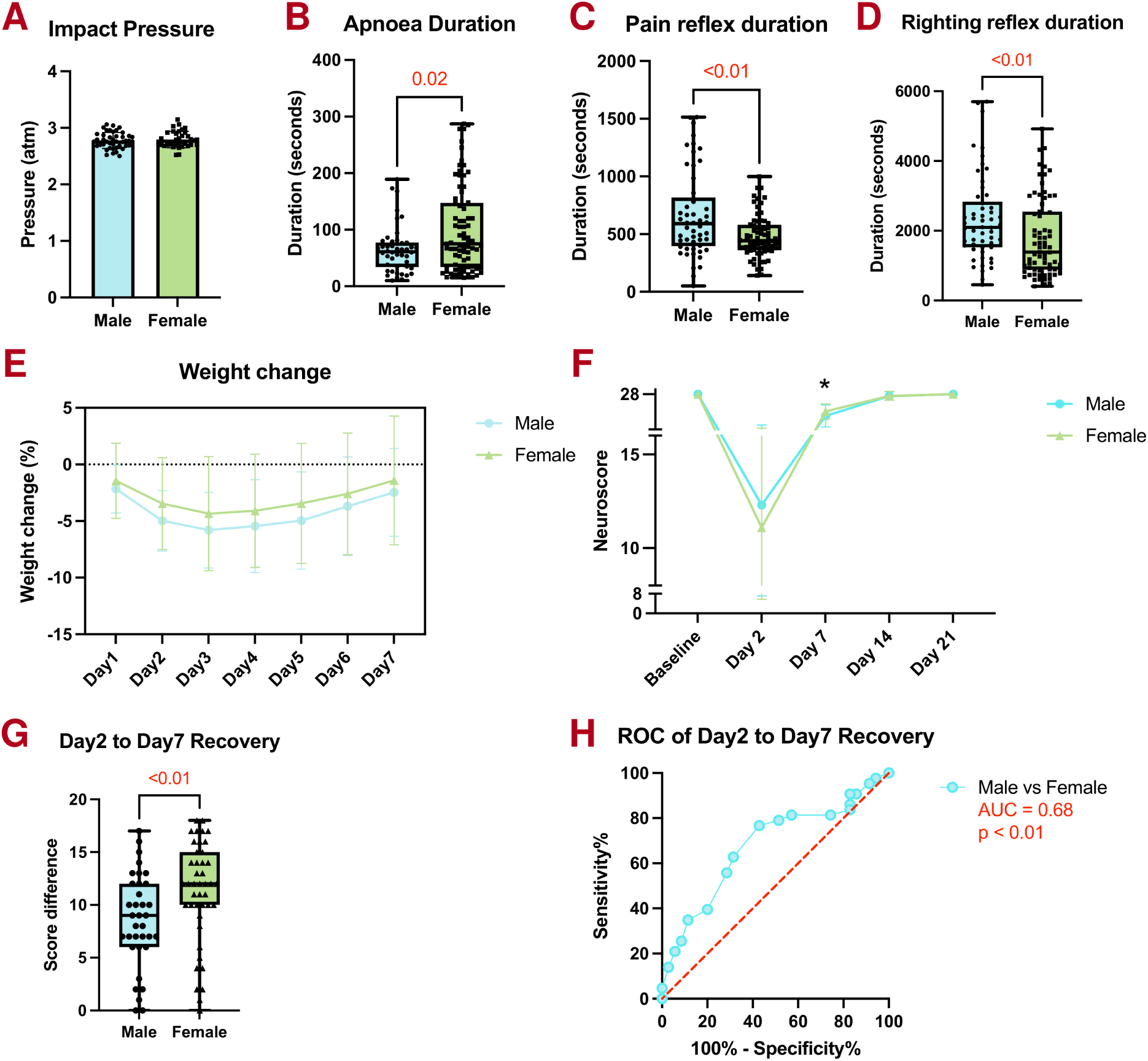
Impact pressure, acute injury responses and recovery measurements post-TBI between male and female rats. A) Impact pressure in male and female rats. B) Females had a longer apnoea duration than males (p = 0.02), whereas males had longer C) pain-reflex (p < 0.01) and D) self-righting durations (p < 0.01). E) Body weight change from the pre-surgery baseline (%) from Day 1 to Day 7 post-TBI. F) Neuroscore at baseline (before TBI) and on Days 2, 7, 14 and 21 post-TBI; females had a higher neuroscore than males on Day 7 (*: p < 0.05). G) Females showed greater neuroscore recovery from Day 2 to Day 7 than males. H) In ROC analysis, the increase in neuroscore from Day 2 to Day 7 discriminated male from female rats (p < 0.01). Impact pressure was analysed using Welch’s t-test; acute injury measurements, Day-7 neuroscore and neuroscore recovery were analysed with Mann–Whitney U tests. Neuroscore and weight trajectories were analysed with two-way repeated measures ANOVA. Data in A, E and F are mean ± SD.

Body weight changed over the first week post-injury (time: F(2.61, 234.4) = 28.12, p < 0.01), with no significant difference between sexes (sex: F(1, 90) = 2.15, p = 0.15; sex × time: F(2.61, 234.4) = 0.35, p = 0.76; Fig 2E). Neuromotor function (neuroscore) was significantly impaired on Day 2 after TBI in both sexes, with gradual recovery until scores reached baseline on Day 21 (time: F(1.68, 130.8) = 546.9, p < 0.01; sex: F(1, 78) = 0.05, p = 0.83; sex × time: F(1.68, 130.8) = 2.59, p = 0.09). On Day 7, females showed a higher neuroscore (p = 0.02) and a greater neuroscore recovery from Day 2 to Day 7 (p < 0.01) than males. In ROC analysis, the change in neuroscore from Day 2 to Day 7 discriminated female from male rats (area under curve (AUC) = 0.68, p < 0.01; Fig 2F to H).

### Male rats have a higher PTE incidence than female rats

After excluding animals with animal welfare concerns, 58 males and 74 females were included and analysed for PTE. Video-EEG 7 months after TBI showed a higher PTE incidence in males (41.4%, 24/58) than in females (23.0%, 17/74; odds ratio 2.37, 95% CI 1.12–5.02; χ² = 5.14, p = 0.02; Fig 3A). Within epileptic rats with scored seizures, mean seizure duration and total seizure number per epileptic rat did not differ between sexes (Fig 3B and C), and seizure class tended to be higher in males (p = 0.06; Fig 3D).

**Figure 3.**
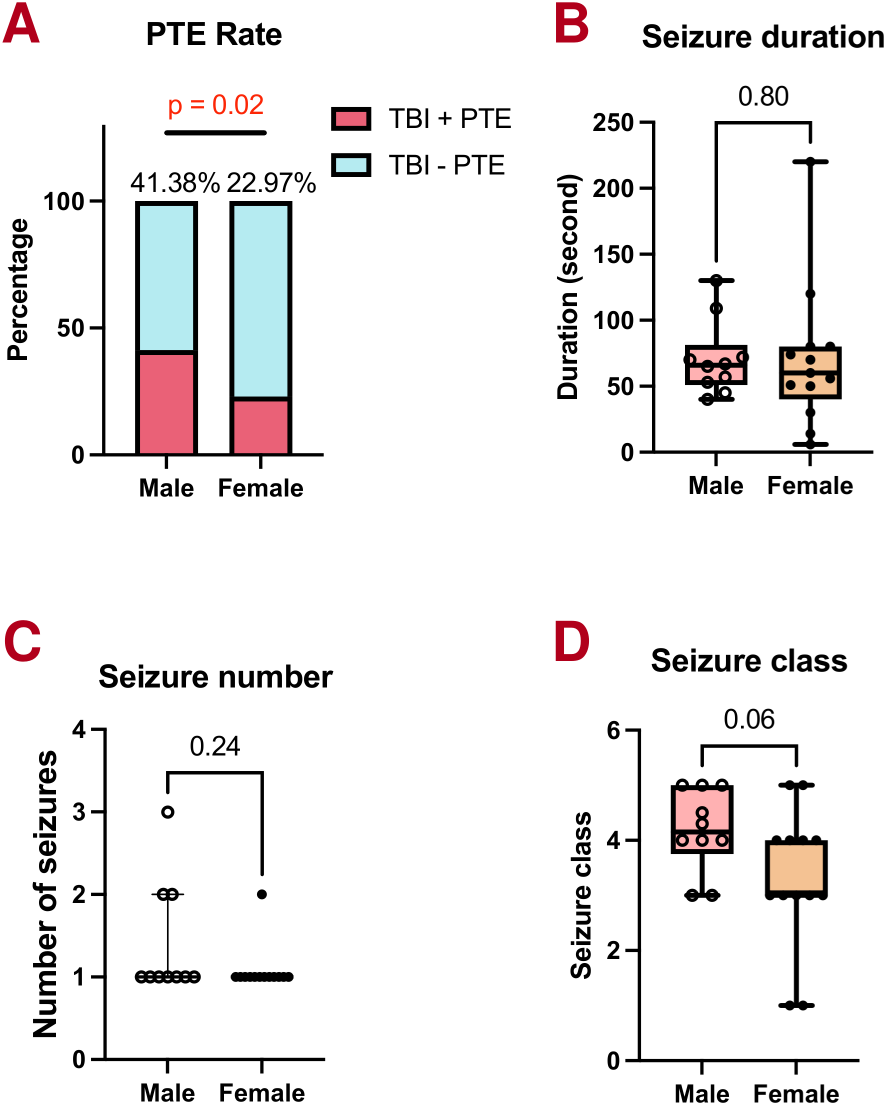
Sex differences in PTE incidence and seizure characteristics. A) Male rats exhibited a significantly higher PTE incidence than female rats (odds ratio 2.37, 95% CI 1.12–5.02; p = 0.02, Pearson’s chi-square test). Within epileptic rats with scored seizures (10 males, 13 females), comparisons between male and female rats were performed for B) mean seizure duration per epileptic rat (p = 0.80), C) total seizure number per epileptic rat (p = 0.24) and D) seizure class (p = 0.06). Seizure duration, seizure number and seizure class were compared using the Mann–Whitney U test.

### Acute injury responses and recovery measurements in relation to subsequent PTE outcome

To explore whether early responses differed by later outcome, animals were retrospectively stratified by PTE outcome (TBI+PTE vs. TBI−PTE).

LFPI impact pressure did not differ among groups (F(3, 75) = 1.10, p = 0.36; Fig 4A). Acute post-injury physiological responses, including apnoea and pain-reflex durations, did not differ significantly, in either sex, between animals that later developed PTE and those that did not. However, among TBI−PTE animals, female rats exhibited a significantly shorter self-righting duration compared with male TBI−PTE rats (median = 1260 s, IQR = 799–1993 s vs. median = 2216 s, IQR = 1550–2903 s; p < 0.01; Fig 4B to D), suggesting that the shorter reflex recovery time in females might be driven by females that did not later develop PTE.

**Figure 4.**
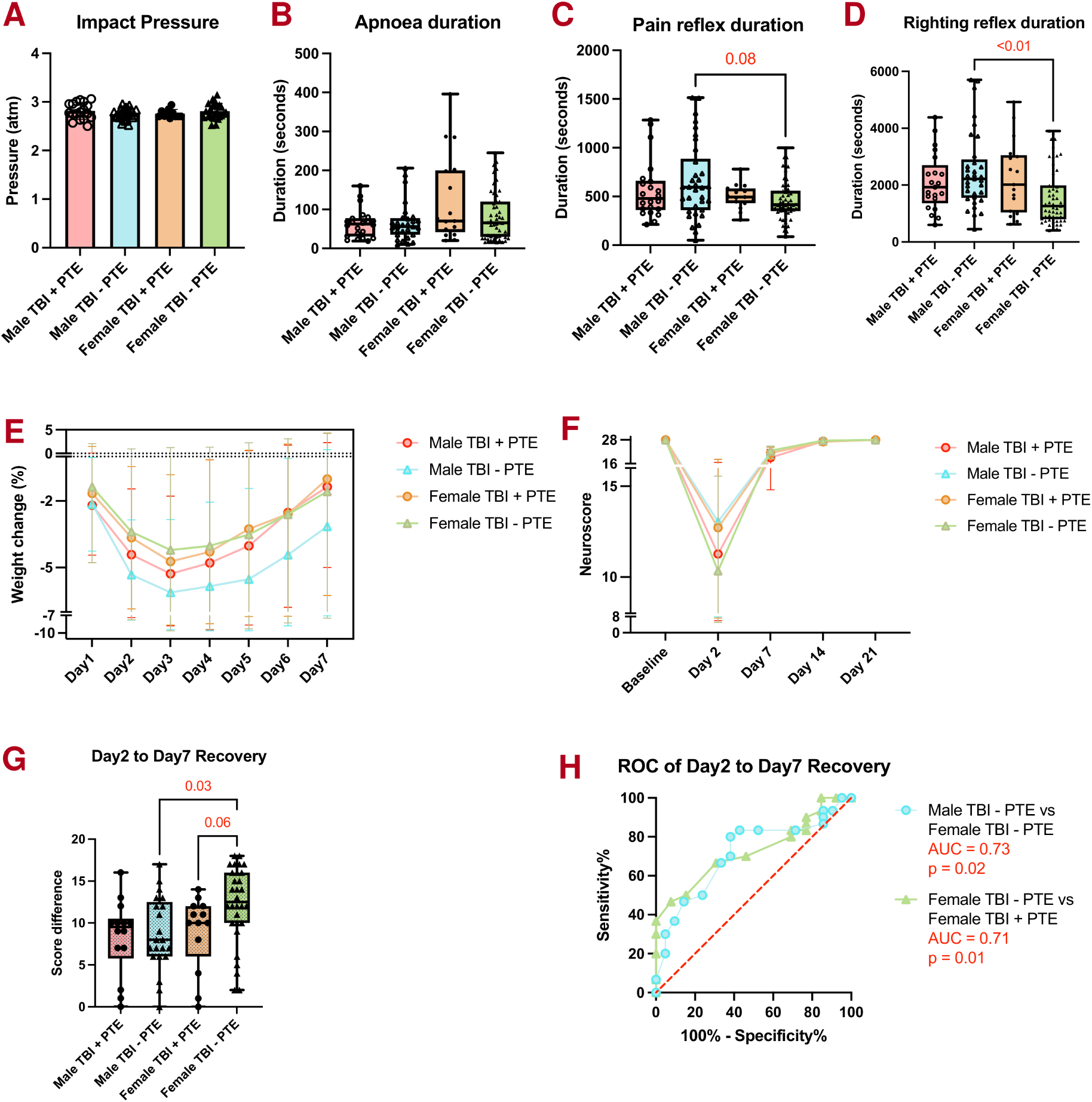
Impact pressure, acute injury responses and recovery measurements following TBI in male and female rats with and without PTE. A) Impact pressure was comparable across all groups. Acute post-injury responses including B) apnoea duration, C) pain-reflex duration, and D) self-righting duration were assessed immediately after TBI. Female TBI−PTE rats exhibited a significantly shorter self-righting duration compared with male TBI−PTE rats (p < 0.01). E) Body-weight change over the first 7 days post-injury showed an initial decline over Days 1–3 followed by gradual recovery in all groups. F) Neuroscore declined on Day 2 and recovered by Day 7 to Day 21, with no significant differences between outcome groups of the same sex. G) Day 2 to Day 7 recovery scores showed greater functional improvement in female TBI−PTE rats than male TBI−PTE rats (p = 0.03), with a non-significant trend compared with female TBI+PTE rats (p = 0.06). H) ROC analyses demonstrated that Day 2 to Day 7 recovery discriminated female TBI−PTE rats from female TBI+PTE rats (p = 0.01) and male TBI−PTE rats (p = 0.02). Impact pressure was analysed with one-way ANOVA, acute injury measurements with Kruskal–Wallis tests and Dunn’s post hoc analysis, and weight and neuroscore trajectories with two-way repeated measures ANOVA. Data in A, E and F are mean ± SD. Animals per group (male TBI+PTE, male TBI−PTE, female TBI+PTE, female TBI−PTE): A) 18, 25, 11, 25; B) 22, 29, 17, 50; C) 22, 34, 15, 54; D) 21, 33, 17, 53; E) 13, 21, 16, 42; F) 15, 21, 14, 30; G) 14, 21, 13, 30.

Post-injury body weight trajectories were similar across all groups. All animals exhibited an initial decline in body weight during the first three days post-TBI, followed by gradual recovery from Day 4 to Day 7, with no significant differences between sexes or PTE outcome groups (group: F(3, 88) = 0.93, p = 0.43; group × time: F(7.84, 230.1) = 0.44, p = 0.89; Fig 4E).

Neuroscore was impaired on Day 2 post-TBI in all groups and gradually recovered to baseline by Day 21 (time: F(1.64, 124.6) = 513.1, p < 0.01; group: F(3, 76) = 1.25, p = 0.30; group × time: F(4.92, 124.6) = 2.40, p = 0.04; Fig 4F). No significant differences in neuroscore were found between outcome groups of the same sex at individual time points after injury. However, female TBI−PTE rats improved more from Day 2 to Day 7 than male TBI−PTE rats (p = 0.03; Fig 4G). A similar trend towards greater early recovery was observed in female TBI−PTE rats compared with female TBI+PTE rats (p = 0.06).

In descriptive, *post hoc* ROC analyses, the change in neuroscore from Day 2 to Day 7 distinguished female TBI−PTE from female TBI+PTE rats (AUC = 0.71, p = 0.01) and from male TBI−PTE rats (AUC = 0.73, p = 0.02; Fig 4H), but did not distinguish male outcome groups.

### Day-7 oestradiol is associated with acute injury responses and subsequent PTE outcome in female rats

To explore whether the post-injury endocrine milieu differed by subsequent PTE outcome, serum oestradiol and progesterone were measured by ELISA on Day 7 in female rats. Day-7 oestradiol was lower in female rats with PTE detected at follow-up (TBI+PTE, mean ± SD = 29.3 ± 7.5 pg/mL, n = 12) than in those without detected PTE (TBI−PTE, mean ± SD = 34.8 ± 7.3 pg/mL, n = 33; Welch’s unpaired t-test, p = 0.04; Fig 5A). Day-7 progesterone concentrations did not differ between TBI+PTE (mean ± SD = 4.39 ± 0.77 ng/mL, n = 12) and TBI−PTE rats (mean ± SD = 4.54 ± 0.62 ng/mL, n = 27; Welch’s unpaired t-test, p = 0.57; Fig 5B).

**Figure 5.**
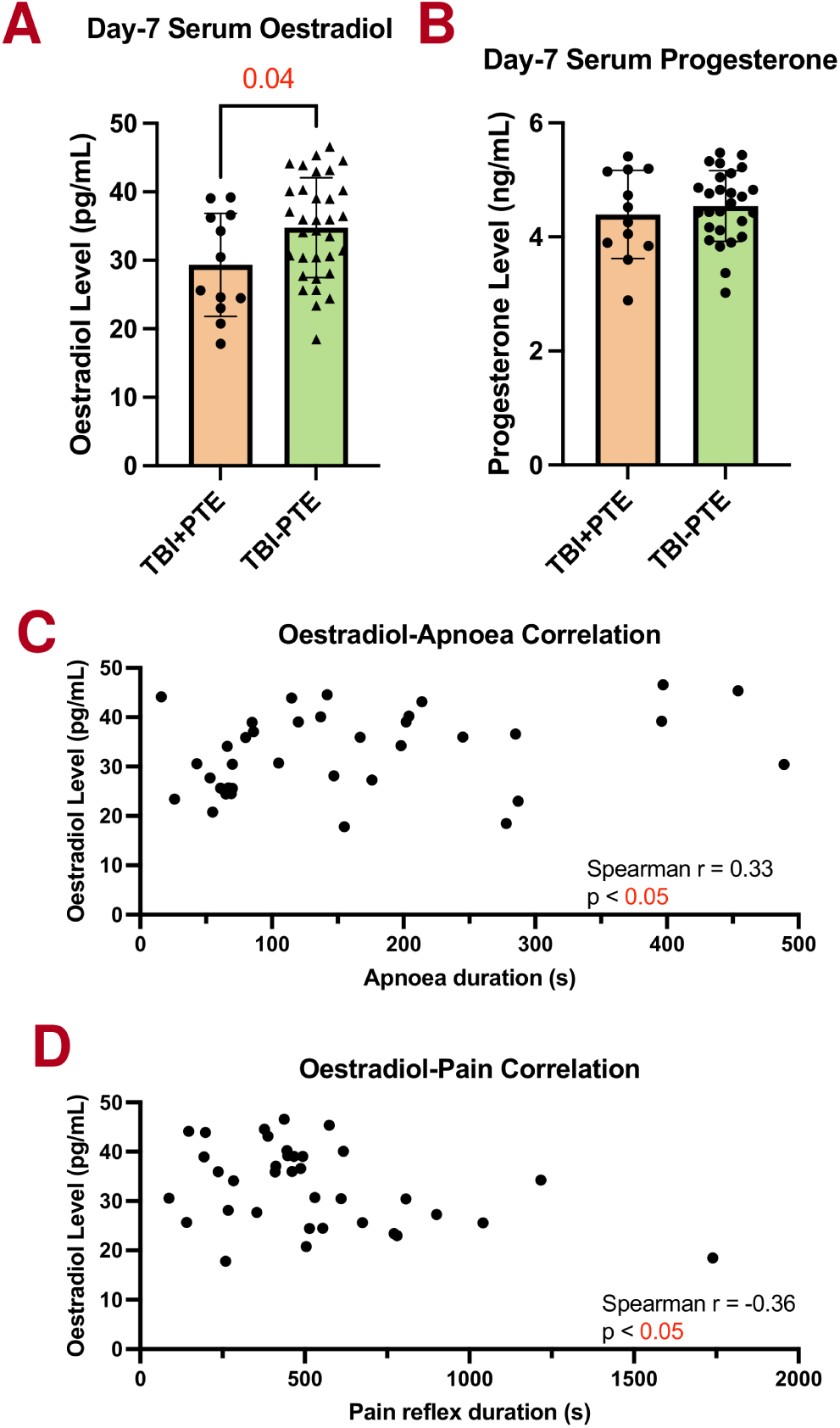
Day-7 serum hormone concentrations in relation to subsequent PTE outcome and correlation with acute injury responses in female rats. A) Serum oestradiol concentration was lower in TBI+PTE (n = 12) than TBI−PTE (n = 33) rats. Individual values and mean ± SD are shown; groups were compared using Welch’s unpaired t-test (p = 0.04). B) Serum progesterone concentration did not differ between TBI+PTE (n = 12) and TBI−PTE (n = 27) rats after outlier exclusion; individual values and mean ± SD are shown (Welch’s unpaired t-test, p = 0.57). C) Day-7 serum oestradiol concentration was positively associated with acute post-injury apnoea duration; the association was assessed using a two-sided Spearman correlation (Spearman’s r = 0.33, 95% CI −0.005 to 0.603; n = 36; p = 0.05). D) Day-7 serum oestradiol concentration was negatively associated with acute post-injury pain-reflex duration (two-sided Spearman correlation; Spearman’s r = −0.36, 95% CI −0.619 to −0.021; n = 36; p = 0.03).

Day-7 oestradiol concentration was positively associated with acute apnoea duration (Spearman’s r = 0.33, 95% CI −0.005 to 0.603; n = 36; p = 0.05; Fig 5C) and negatively associated with pain-reflex duration (Spearman’s r = −0.36, 95% CI −0.619 to −0.021; n = 36; p = 0.03; Fig 5D). There was no significant association with self-righting duration (graph not shown, Spearman’s r = −0.15, 95% CI −0.464 to 0.198; n = 36; p = 0.38). Progesterone was not significantly associated with any acute injury measure.

## Discussion

In this study, we compared acute injury responses, recovery and PTE between male and female rats after LFPI. We also related Day-7 oestradiol and progesterone to PTE outcome and to the acute injury response. Despite comparable injury induction, females recovered reflexes and neuromotor function faster and had a lower incidence of PTE. Within females, early neuromotor recovery tended to be greater in animals without PTE. Day-7 oestradiol was lower in females that developed PTE and was associated with longer apnoea and shorter pain-reflex duration, whereas progesterone showed no association. Biological sex is therefore a determinant of post-traumatic epileptogenesis, and oestrogen signalling after injury is a candidate mechanism.

Male rats had a higher incidence of PTE than females (41.4% versus 23.0%; odds ratio 2.37, 95% CI 1.12–5.02; p = 0.02), with a trend towards more severe seizures. Mortality did not differ between sexes, and seizure number and duration in epileptic rats were similar, so survivor selection and unequal seizure detection within the 30-day recording are unlikely to explain this difference. The result agrees with the lower PTE incidence in female mice after controlled cortical impact ^24^, and extends it to a second species and injury model in a larger cohort. Because injury was matched, this is controlled evidence that biological sex affects susceptibility to PTE after moderate to severe TBI, independent of the injury mechanism and age that confound clinical cohorts, and sex should be treated as a biological variable in PTE research and in preclinical testing of anti-epileptogenic treatments.

Exploratory stratification by outcome identified candidate markers. Female TBI−PTE rats had shorter self-righting times than male TBI−PTE rats, whereas the sexes did not differ among TBI+PTE animals. Female rats without PTE also improved more from Day 2 to Day 7, and in descriptive ROC analyses this early recovery discriminated them from both female TBI+PTE and male TBI−PTE rats. In an earlier LFPI study in male rats, neuroscore did not discriminate rats that developed epilepsy, whereas early weight loss did ^34^. Our males agree on neuroscore, but weight did not differ by outcome in either sex, and early recovery discriminated outcome only in females. Early recovery is therefore a candidate biomarker in females, and PTE biomarkers should be validated separately in each sex.

We measured post-injury oestradiol and progesterone to test whether endocrine status was associated with later PTE outcome. Blood was collected 7 days after TBI to avoid prolonged anaesthesia and added mortality in the acute phase. In females, higher Day-7 oestradiol was associated with shorter pain-reflex duration but longer apnoea, and not with self-righting. Because these measures capture different aspects of the immediate response to LFPI, the pattern does not indicate consistently milder injury. Apnoea and pain-reflex durations also did not differ significantly between female outcome groups (Fig 4B and C), which argues against oestradiol being a marker of injury severity. Additionally, reflex recovery occurred earlier than blood sampling, so the association cannot establish that oestradiol could improve recovery. Instead, Day-7 levels may reflect pre-existing endocrine differences and the response to injury. Hypoxic conditioning could explain the apnoea finding ^35^, but we did not measure cerebral oxygenation.

Sex hormones could impact both seizure susceptibility and epileptogenesis, but the direction of their effects is unclear. Oestradiol has been reported to be proconvulsant. In one study, oestradiol facilitated kainic acid-induced seizures but not flurothyl-induced seizures in ovariectomised rats ^36^. Oestradiol shortened the latency to kainic acid-induced seizures while limiting later seizure stages through neuropeptide Y release ^37^. Seizure initiation and severity can therefore respond differently to the same hormone, and both differ from epileptogenesis, the development of an enduring propensity to generate spontaneous seizures ^38^.

Receptor studies suggest how oestradiol could act on the injured brain. After LFPI in male rats, intravenous 17β-oestradiol or the GPER1 agonist G-1 given one hour after injury increased neuronal survival and reduced neuronal degeneration, apoptosis and astrogliosis at 24 hours ^39^. In ovariectomised female rats with diffuse TBI, ERα- and ERβ-selective agonists reduced blood–brain barrier permeability and oedema and improved neurological scores ^40^. Barrier protection is a possible link to epileptogenesis. After barrier disruption, albumin uptake through astrocytic TGF-β receptor signalling impairs potassium buffering and is followed by delayed epileptiform activity, which receptor blockade reduces ^41^. Whether oestrogen receptor signalling interrupts this pathway after LFPI is untested. Oestrogen could facilitate individual seizures under some conditions while opposing the processes that make the injured brain epileptic. The lower Day-7 oestradiol in females with PTE at 7 months is compatible with this anti-epileptogenic possibility, but it cannot establish disease modification or exclude acute proconvulsant effects. Hormones were not measured in males, so this female-only association cannot by itself explain the sex difference in PTE.

Higher serum oestradiol does not always mean better recovery. In patients with severe TBI, higher oestradiol trajectories in the first week were associated with greater mortality and poorer global functional outcome ^42^. Oestradiol given four hours before LFPI improved outcomes in male but not female rats ^43^. These outcomes differ from PTE and do not contradict our result. Serum oestradiol reflects the systemic stress response as well as gonadal function, and may not represent brain exposure, because hippocampal neurons of adult male rats synthesise oestradiol ^44^. A Day-7 serum value may therefore mark the endocrine response to injury rather than hormone signalling in the brain.

Progesterone did not differ between outcome groups. Two large phase III trials found no improvement in functional outcome with progesterone after acute TBI ^45,46^, but neither tested PTE prevention. Preclinically, progesterone was neuroprotective after controlled cortical impact in immature female rats ^47^ and its metabolite allopregnanolone has anti-seizure actions ^48,49^, whereas selective activation of limbic progesterone receptors increased neuronal excitability and exacerbated seizures in female rats ^50^. Serum measurement at a single time point cannot capture these signalling pathways, so our result neither supports oestradiol-specific protection nor excludes confounding by oestrous-cycle stage.

Our hormone findings are exploratory. Measurements were made on Day 7 only, without pre-injury baselines or full oestrous-cycle staging. Because EEG monitoring began at 7 months, we cannot establish when epilepsy began or whether the Day-7 sample preceded the first spontaneous seizure. Testing the proposed mechanism will require longitudinal hormone sampling in both sexes, hormone or receptor manipulation after TBI with measurement of barrier and glial responses, and EEG from the early post-injury period, including follow-up after treatment withdrawal to separate disease modification from seizure suppression.

Outcome stratification and ROC analyses were retrospective and need validation in prespecified cohorts. The molecular and cellular pathways behind this sex difference, such as sex-dependent neuroinflammation, blood–brain barrier dysfunction, neuronal injury and tau phosphorylation, were not examined here and are the next step, together with behaviour beyond neuromotor function.

In summary, after matched injury, male rats developed PTE more often and recovered neuromotor function more slowly than females. In females, lower Day-7 oestradiol was associated with later PTE and with the acute injury response, which makes oestrogen signalling a candidate pathway in post-traumatic epileptogenesis. Serum oestradiol is measurable in routine clinical samples, so this association can be tested in existing TBI cohorts with long-term seizure follow-up. Studies of TBI and PTE should include both sexes, track hormonal status over time and validate candidate markers in prespecified cohorts, and anti-epileptogenic treatments should be tested in both sexes.

## CRediT authorship contribution statement

Runxuan Lin: Methodology, Investigation, Formal analysis, Visualization, Writing – original draft, Writing – review & editing. Debbie Chong: Investigation, Formal analysis, Writing – review & editing. Tamara Baker: Investigation, Formal analysis, Writing – review & editing. Zining Liu: Investigation, Formal analysis, Writing – review & editing. Mohit Javalgekar: Investigation, Formal analysis, Writing – review & editing. Idrish Ali: Investigation, Formal analysis, Writing – review & editing. Emma Braine: Investigation, Formal analysis, Writing – review & editing. Nigel C. Jones: Writing – review & editing. Yifan Huang: Investigation, Formal analysis, Writing – review & editing. Sandy R. Shultz: Writing – review & editing. Terence J. O’Brien: Writing – review & editing. Pablo M. Casillas-Espinosa: Conceptualization, Methodology, Funding acquisition, Investigation, Formal analysis, Writing – review & editing.

## Data Availability

The data that support the findings of this study are available from the corresponding author upon reasonable request. GraphPad Prism was used for data analysis in this manuscript.

## Declaration of generative AI

During the preparation of this work the authors used Claude (Anthropic) to check grammar, suggest wording, check reported values against the analysis output and format the manuscript. After using this tool, the authors reviewed and edited the content as needed and take full responsibility for the content of the published article.

